# Pyrrolysine is a critical residue in MttB, the trimethylamine methyltransferase

**DOI:** 10.64898/2026.12.08.772296

**Authors:** Ruisheng Jiang, Liwen Zhang, Joseph A. Krzycki

## Abstract

MttB, the trimethylamine (TMA) methyltransferase, initiates methanogensis from TMA by methylating its cognate corrinoid protein MttC. MttB is one of few enzymes known to possess pyrrolysine, the 22^nd^ amino acid. The pyrroline ring of pyrrolysine is proposed to form a TMA-pyrrolysine adduct prior to methyl group transfer. To test this idea, MttB from *Methanosarcina barkeri* was recombinantly produced in the genetically tractable methanogen *Methanosarcina acetivorans*. MttB exhibited high specificity for TMA with monomethylamine or dimethylamine demethylated at 200-fold lower rates. Site directed mutagenesis of the Pyl residue decreased activity by 0.1-0.8% of wild type. Mass spectral analysis demonstrated at least some of the remaining activity was due to traces of host wild type enzyme from *M. acetivorans* present in the recombinant *M. barkeri* MttB preparations. Kinetic analysis of two Pyl substitution variants supported this conclusion. Borohydride inhibition further evidenced pyrrolysine-dependent catalysis. Borohydride selectively reduces few moieties in proteins, including imine bonds such as that in pyrrolysine. Pre-treatment with borohydride greatly diminished MttB activity. Formation of the pyrrolysine-methylamine adduct prevented borohydride reduction. Addition of TMA, dimethylamine, or monomethylamine protected MttB from borohydride inhibition. The low activity found in the *M. barkeri* Pyl substitution MttB variants was not detectable after borohydride treatment. Alignment of the MttB structure with that of the substrate bound glycine betaine methyltransferase supports our hypothesis that, prior to methyl transfer, pyrrolysine positions the methylamine substrate into the same space with respect to the rest of the TIM barrel as other characterized members of the MttB superfamily.

## Introduction

The microbial metabolism of trimethylamine (TMA) has received much attention in recent years because of its proposed links to human health. Certain members of the gut microbiota produce TMA from dietary quaternary amines such as choline or L-carnitine (1, 2). Subsequently TMA is oxidized in the liver to trimethylamine-N-oxide (TMAO) (3, 4). Higher concentrations of serum TMAO have been linked to diseases ranging from atherosclerosis to cancer (3, 5–8).

The realization that gut microbial production of TMA is detrimental has led to increased interest in microbial metabolism that might decrease TMA net production in the gut. One such process is methanogenesis from TMA which occurs in the digestive systems of animals (9, 10). Consequently, TMA dependent methane formation has been proposed as a means of lowering net TMA production by the gut microbiota (11).

Methanogenesis from TMA involves the sequential demethylation of TMA with the intermediate production of dimethylamine (DMA) and monomethylamine (MMA) (12). Different methyltransferases demethylate their target methylamine and transfer the methyl group to a cognate corrinoid protein. The corrinoid proteins are subsequently demethylated to form methyl-CoM, the precursor to both methane and carbon dioxide (13–15). Three enzymes are thereby required for the methanogen to initiate the conversion of TMA completely to methane and CO_2_. The demethylation of TMA is catalyzed by MttB, DMA is subsequently demethylated by MtbB, and MMA by MtmB (13–15). Each of these methyltransferases is further notable in that they are the only known examples of proteins in which the 22^nd^ genetically encoded amino acid, pyrrolysine (Pyl), is proposed to play a functional role (16, 17).

Two crystal structures of MtmB were obtained from solutions containing either NaCl or (NH_4_)_2_SO_4_ (18). The former structure possessed underivatized Pyl, whereas in the latter structure Pyl possessed an amine group at the C-2 position of the pyrroline ring. The reactivity of the Pyl ring was confirmed with other nucleophiles which modified the same position (19, 20). Further, Pyl was found on the C-terminal side of the MtmB, which in such TIM barrels is the site of catalysis (21). These findings supported the proposal that the amine group of MMA might also bind the pyrrolysine ring via the C-2 position prior to methyl group transfer (18). This was hypothesized to orient the methyl group towards the incoming Co(I) cofactor of the cognate corrinoid protein. With the demonstration that Pyl was present in all three methylamine methyltransferases (22) this hypothesis was extended to the binding of DMA or TMA to the pyrrolysyl residues of MtbB and MttB, respectively (23).

The linkage between pyrrolysine and methylamine demethylation is further exemplified by the genes underlying both. All genes encoding methylamine methyltransferases have a conserved internal UAG codon encoding the Pyl residue. Further, the methylamine genes are often found near the *pyl* genes which are responsible for the genetic encoding (*pylT, pylS*) and biosynthesis (*pylB, pylC, pylD*) of pyrrolysine (17, 23–26). Significantly, deletion of *pylT* (27), *pylTS*, or *pylBCD* (28) from the genetically tractable methanogen *Methanosarcina acetivorans* led to the inability to utilize methylamines, but not other substrates. Substitution of the UAG codon *mttB* with other codons led to the same *in vivo* phenotype, but the effect on enzyme activity was not directly examined (28).

The crystal structure of the TMA methyltransferase MttB in complex with the Co(II) form of MttC, its cognate corrinoid protein, was recently solved (20). Like MtmB, MttB is a TIM barrel with Pyl present in the catalytic site which is further defined by the bound corrinoid protein. Indeed, modeling of TMA onto the C-2 position of the pyrroline ring in MttB brought one of the substrate methyl groups within 4.5 Å of the central Co(II) ion of the cofactor of the corrinoid protein (20). The distance from TMA to the cobalt ion is thought to decrease in the active Co(I) form of the corrinoid which is tetracoordinate, rather than the non-catalytic pentacoordinate Co(II) form found in the crystal structure (20, 29). The crystal structure also revealed a water which was H-bonded to the hydroxyl of Y364, as well as to the imine nitrogen of pyrrolysine. This water was proposed to play a role in the protonation of the imine nitrogen upon formation of the TMA-Pyl adduct (Fig. S1). Replacement of Y364 with phenylalanine led to a significant decrease in the overall rate of the methyltransferase reaction (20).

In spite of the interest in pyrrolysine as a genetically encoded non-canonical amino acid, and the potential role that MttB might play in human health, the effect of modifying or replacing pyrrolysine on the *in vitro* activity of MttB has never been examined. Attempts to recombinantly express *mttB* and *pyl* genes in *E. coli* did not yield soluble MttB. Therefore, we expressed the *mttB* gene from *Methanosarcina barkeri* in the genetically tractable species *M. acetivorans* and produced affinity tagged MttB. The resultant enzyme and its variants were used to probe the specificity of MttB for TMA as well as necessity of the pyrrolysine and its imine bond for the TMA methyltransferase in the methylation of the cognate corrinoid protein, MttC.

## Results

### Kinetics of the methylation of corrinoid protein by MttB

Previously we used Lineweaver-Burke analysis to estimate the kinetic values the wild type and the Y364F variant of MttB (20). However, we have not documented the spectral changes of the MttC corrinoid protein during methylation (Fig. 1) which were used extensively in the following experiments. Corrinoid-dependent enzymes such as MttB methylate the Co(I) redox state of their cognate corrinoid protein, thereby converting it to the methyl-Co(III) form (30) which can be distinguished by their visible spectra (31). We showed Co(I)-MttC has an absorbance maximum at 386 nm which decreases upon the addition of MttB and TMA and is mirrored by an increase in an absorbance maximum at 534 nm corresponding to methyl-Co(III)-MttC (Fig. 1A). Isosbestic points at 439 and 593 nm were monitored to ensure that the Co(I) form was converted to methyl-Co(III) without accumulation of Co(II)-MttC, a non-catalytic form of the cofactor (Fig. 1B). Equivalent rates of enzyme activity were obtained for MttB using either disappearance of Co(I)-MttC or the appearance of methyl-Co(III)-MttC (Fig. 1C).

**Fig 1.**
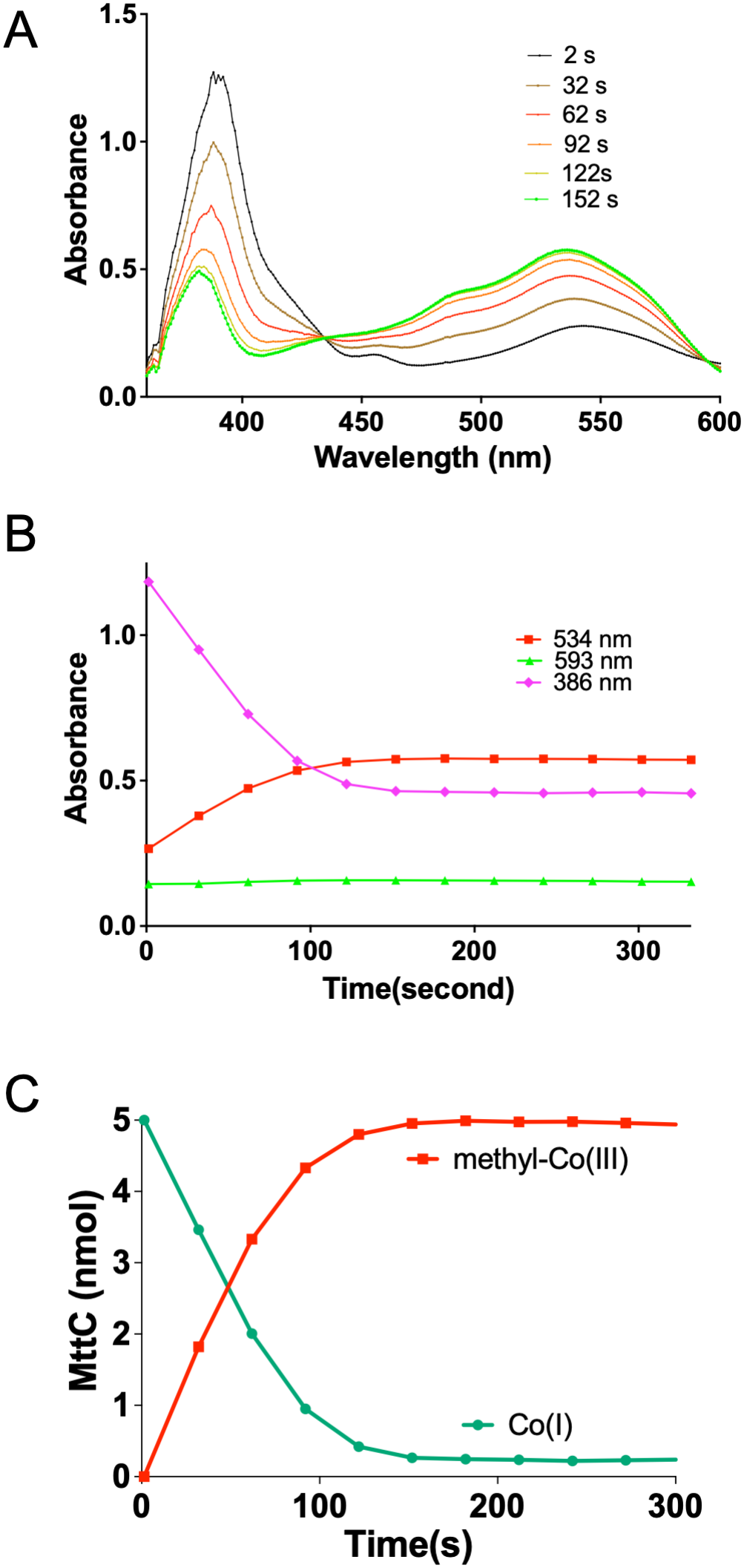
Spectral assay of Co(I)-MttC methylation by MttB. (A) MttC was reduced using RamA and Ti(III)citrate to the active Co(I) state. The reaction was then initiated by addition of recombinant MttB. Specta were recorded at the indicated times after the start of the reaction. (B) The reaction was followed by loss of the Co(I) peak at 386 nm due to consumption of Co(I)-MttC, and the increase at 534 nm due to formation of methyl-Co(III)-MttC. The isosbestic point at 593 nm was monitored to ensure that conversion of Co(I)-MttC to methyl-Co(III)-MttC occurred without accumulation of side products such as Co(II)-MttC. (C) Empirically calculated extinction coefficients (Table S1) were employed to estimate quantities of Co(I)-MttC consumed and methyl-Co(III)-MttC formed.

We performed dual substrate kinetic analysis of the MttB mediated methylation of Co(I)-MttC (Fig. 2). Kinetic parameters were then estimated by global non-linear regression of the enzyme rate versus TMA concentrations at various Co(I)-MttC concentrations in duplicate (Fig. 2A). The Km value obtained was 58 μM TMA (95% CL: 34-99 μM) with a Vmax of 710 nmol•min^−1^•mg^−1^ (95%CL: 590-840 nmol•min^−1^•mg^−1^). These values are near to those reported previously for Lineweaver Burke analysis with linear regression of MttB kinetics with respect to TMA at a fixed concentration of MttC (20). The global non-linear regression analysis was repeated but with this time using MttC as the variable at set concentrations of MttB (Fig. 2B). The Km for Co(I)-MttC was estimated at 11 μM MttC (95% CL: 4.3 to 32 μM) with a Vmax of 690 nmol•min^−1^•mg^−1^ (.1 480-1200 nmol•min^−1^•mg^−1^). The following experiments were therefore conducted with 30 μM Co(I)-MttC.

**Fig 2.**
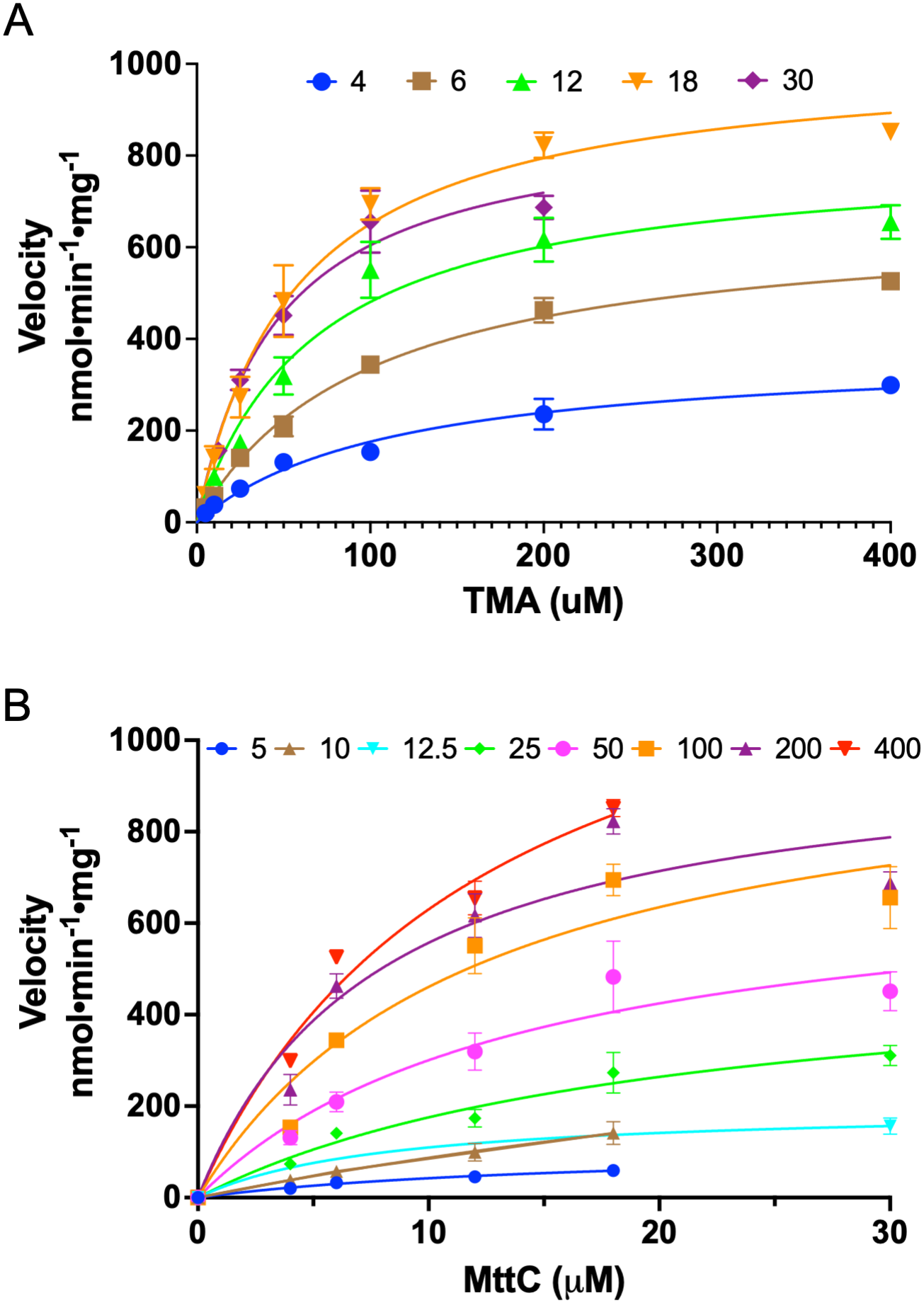
Dependance of MttB velocity on (A) TMA and (B) Co(I)-MttC. The curves were fit using non-linear regression to the Michaelis-Menten equation using Prism. Each assay was performed in duplicate.

### MttB slowly methylates Co(I)-MttC with DMA or MMA

The ability to MttB to methylate its cognate corrinoid protein with the products of TMA demethylation has never been tested. We found that either DMA or MMA served to methylate Co(I)-MttC, albeit slowly (Fig. 3). MttB produced methylated MttC with DMA or MMA at the rates of 3.4 or 4.3 nmol•min^−1^•mg^−1^ respectively (average of duplicate reactions). This documents for the first time that the active site of the TMA methyltransferase actively recognizes its substrate with high specificity, with much lower activities with other methylamines.

**Fig 3.**
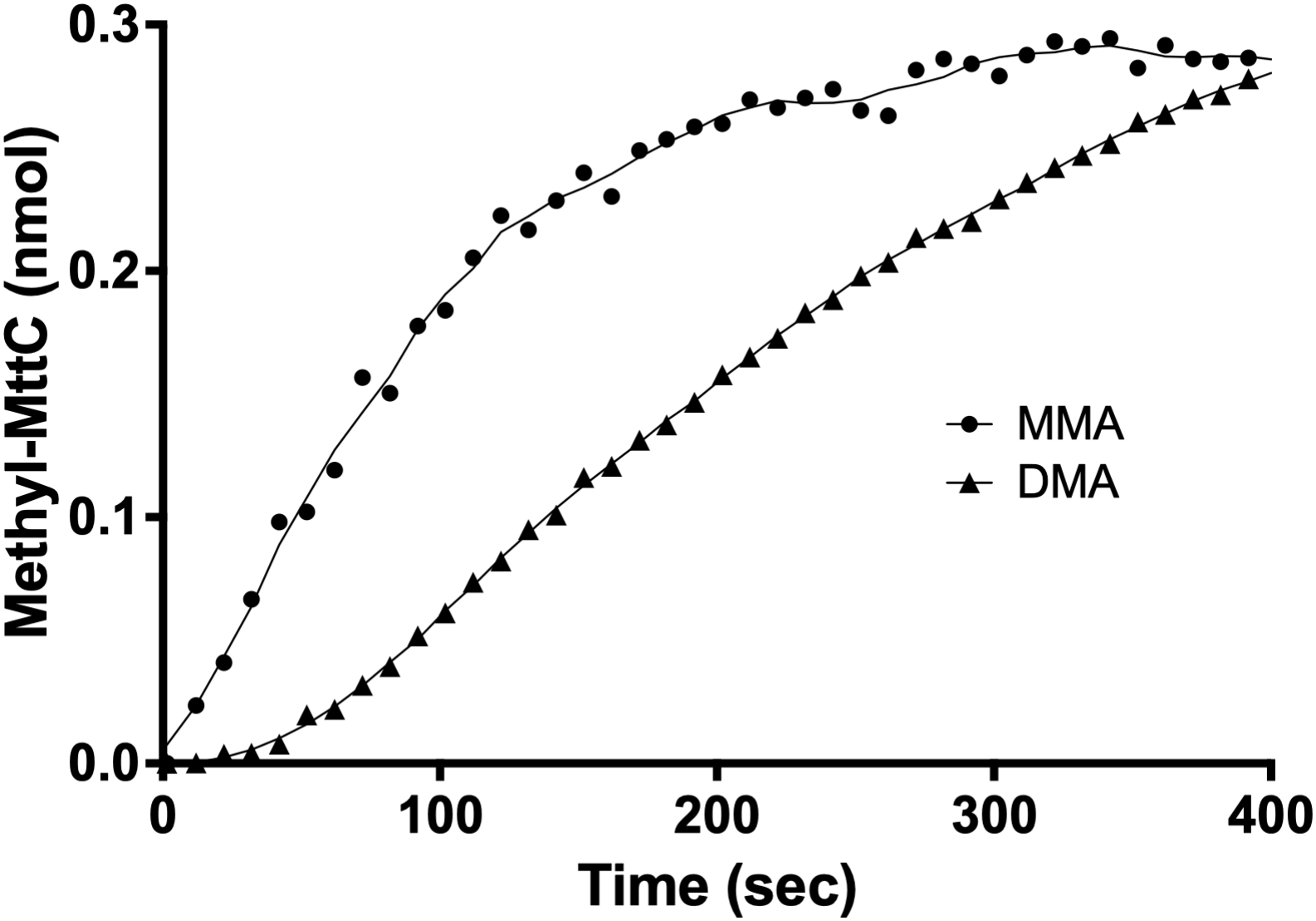
The low activities of MttB with MMA or DMA reveal the specificity of the enzyme for TMA. Single time courses are presented for MttB incubated in the presence of 100 mM of DMA or MMA where the methylation of Co(I)-MttC monitored.

### Site directed mutagenesis of pyrrolysine drastically decreases MttB activity

We next tested the effect of substituting pyrrolysine with different residues. The *M. barkeri* MS *mttB* gene can be expressed in *M. acetivorans* (20) and we used this system to generate a series of MttB variants in which pyrrolysine was substituted with lysine, glutamate, tryptophan, histidine or arginine. These were residues corresponding to the Pyl position in alignments (data not shown) of Pyl and non-Pyl MttB superfamily members (31). Each of the isolated variants was then tested for the ability to methylate Co(I)-MttC with TMA. We found that the activity of each MttB variant was greatly reduced, ranging from 0.1% to 0.8% of wild type activity measured under the same conditions (Table 1). Two of the mutants were selected for kinetic analysis with values estimated by non-linear regression (Fig. 4). The O:H variant and O:W variants had respectively Vmax estimates of 7.1 (95% CL: 6.7-7.4) and 0.98 (95% CL:0.88-1.1) nmol•min^−1^•mg^−1^. The Km for TMA was respectively, 54 (CL: 46-64) and 59 (CL: 41-83) μM. While the Vmax is greatly decreased, the Km of both mutants remained very near of that of the wild type.

**Table 1.** Effect of replacing pyrrolysine in MttB on the rate of methylation of Co(I)-MttC.

| Enzyme | Activity<br>μmol min<sup>-1</sup> mg<sup>-1</sup> | % WT activity |
|---|---|---|
| WT | 712 ± 39 | 100 ± 6% |
| O:K | 3.9 ± 3.1 | 0.5 ± 0.4% |
| O:E | 0.83 ± 0.08 | 0.12 ± 0.01% |
| O:W | 0.85 ± 0.03 | 0.12 ± 0.005% |
| O:H | 5.6 ± 0.2 | 0.8 ± 0.003% |
| O:R | 0.43 ± 0.04 | 0.06 ± 0.005% |

**Fig 4.**
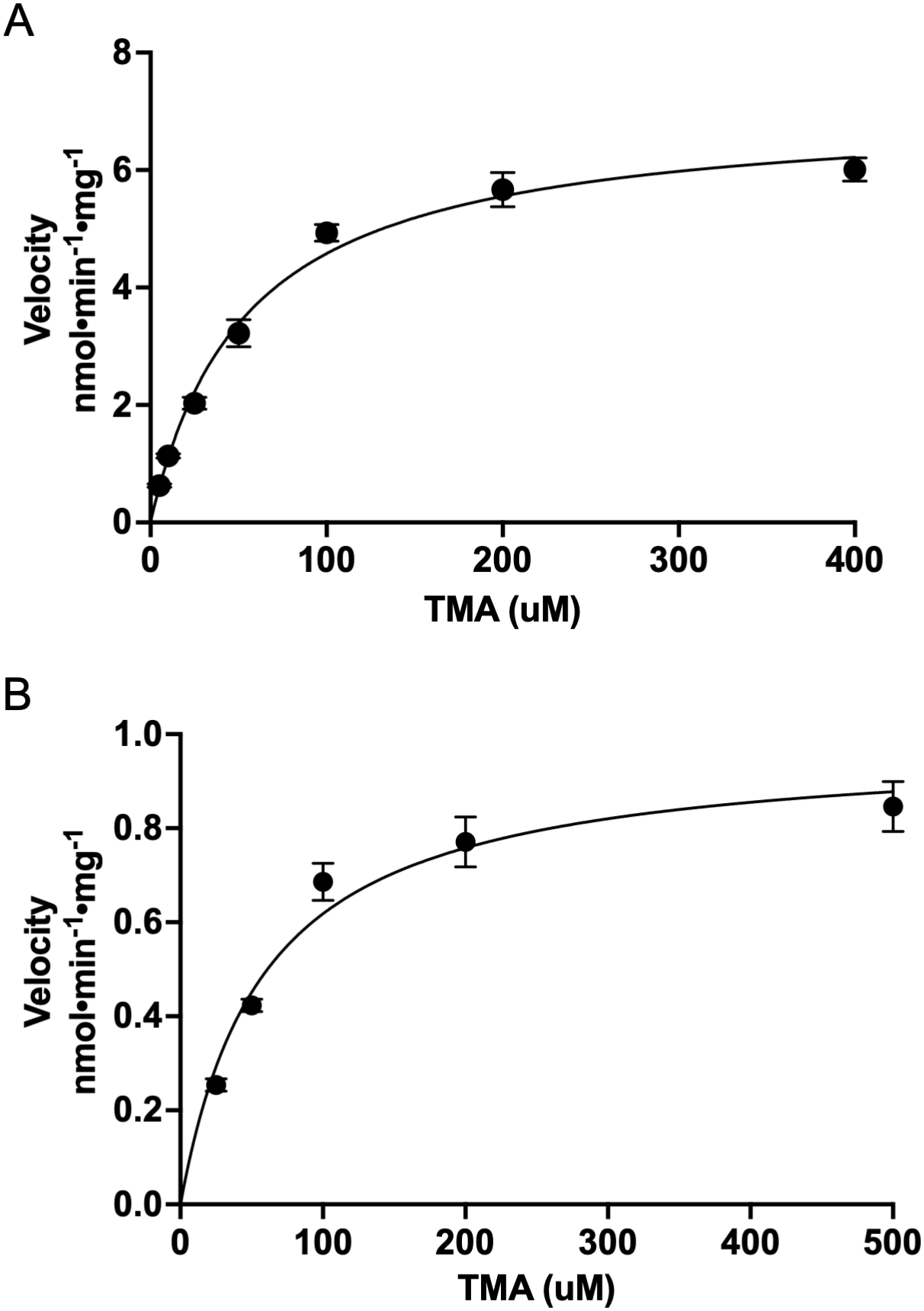
Kinetic analysis of two MttB variants in which the pyrrolysine residue was substituted with two different canonical residues. (A) Kinetics of the O:H MttB variant. (B) Kinetics of the O:W MttB variant. Each point represents triplicate replicates with standard deviation indicated.

### Preparations of *M. barkeri* MttB variants possess trace amounts of the host wild type enzyme

The above kinetics could result if the two recombinant *M. barkeri* MttB variants were contaminated with wild type host (*M. acetivorans*) MttB1 or MttB2. Whereas only one copy of the *mttB* gene is found in the genome of *M. barkeri*, two homologs are found in *M. acetivorans* producing MttB1 and MttB2 (32). The three MttB proteins from the two species average 91% identity. *M. barkeri* MttB was shown to be a multimer upon first characterization (14) and the crystal structure confirmed MttB as a homohexamer (20). Thus, it is possible that affinity-tagged *M. barkeri* MttB could associate with untagged *M. acetivorans* enzyme.

We therefore subjected duplicate samples of the recombinant O:H and O:W MttB variants to proteomic analysis. The samples were digested with trypsin and the constituent individual peptides sequenced by LC-MS/MS. The MttB from *M. barkeri* MS was by far the predominant protein. Additionally, unique peptides from *M. acetivorans* MttB1 and MttB2 were readily identified in both variant preparations (Table S2, Table S3).

emPAI values are often used to quantitate percentages of proteins following proteomic analysis (33, 34). However, emPAI values saturate for high abundance proteins and become inaccurate (35) (Table S2). Therefore, the LC ion peaks corresponding to the unique peptides for a particular MttB protein were integrated and summed to estimate percentages attributable to the different MttB proteins present (Table S3). The average abundance of host *M. acetivorans* MttB1 and MttB2 together in the recombinant

*M. barkeri* MttB preparation was 2.8% for the O:H variant versus 0.4% of the O:W variant. It is notable that this seven-fold variation in the amount of *M. acetivorans* MttB1/MttB2 is close to the fold difference in the Vmax observed for these two MttB variants. This suggests some, if not all, of the activity detectable in these recombinant *M. barkeri* Pyl substitution MttB variants likely arises from host *M. acetivorans* MttB1 and MttB2. **Sodium borohydride is a potent inhibitor of MttB**. The low activity in our preparations of the Pyl-substitution MttB variants led us to explore another route to testing the importance of the residue for MttB activity. We therefore tested MttB for sensitivity to NaBH_4_, a reagent known to specifically reduce imine bonds and not known to reduce any of the unoxidized twenty canonical amino acids (36–38). Previous work in our laboratory supported the inhibition of the MMA and DMA methyltransferase activity by pre-treatment with NaBH_4_ (39), but this was never tested with MttB. Aliquots of MttB were incubated for 5 minutes with different concentrations of borohydride at 37°C. The reagent was then rapidly removed by passage of the protein samples through Sephadex G-25 spin columns (40), then assayed for the ability to methylate Co(I)-MttC with TMA (Fig. 5). The resultant MttB was greatly diminished in activity dependent upon the borohydride concentration employed.

**Fig 5.**
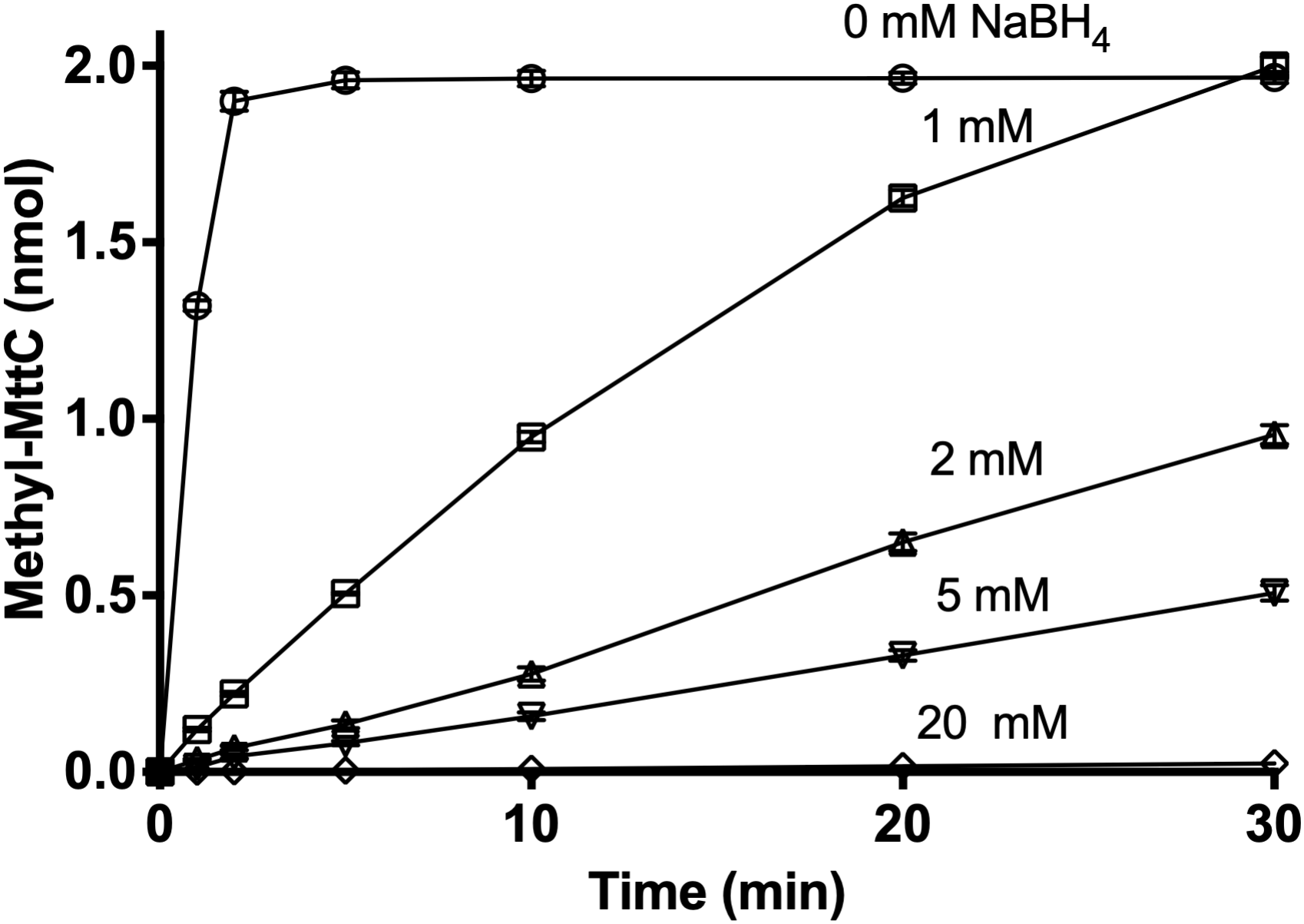
Borohydride treatment of MttB reduces enzyme activity. Enzyme samples were pre-treated with NaBH_4_ prior to rapid removal of the reductant by centrifugal gel permeation. Equivalent amounts of each sample were then assayed for the ability to methylate Co(I)-MttC with TMA. Each value represents the average of two timepoints.

### Substrate protects MttB from borohydride inactivation

The reduction of the imine bond by borohydride would be expected to prevent the formation of a methylamine-Pyl adduct prior to methyl group transfer. However, if the adduct forms and remains at some steady state concentration prior to borohydride exposure, it may protect pyrrolysine from further reduction by borohydride. We therefore exposed MttB to the same concentration of NaBH_4_ for the same period and at the same pH in the presence of each of the demonstrated methylamine substrates of MttB (Fig. 6). In comparison to controls each of the substrate methylamines afforded protection from borohydride inactivation. In keeping with the rate of conversion of TMA into DMA by the enzyme, TMA gave the best protection while the product DMA gave slightly less protection. MMA was least effective in protecting the enzyme against borohydride. These results support the hypothesis that a pyrrolysine-methylamine adduct is formed prior to methyl group transfer.

**Fig 6.**
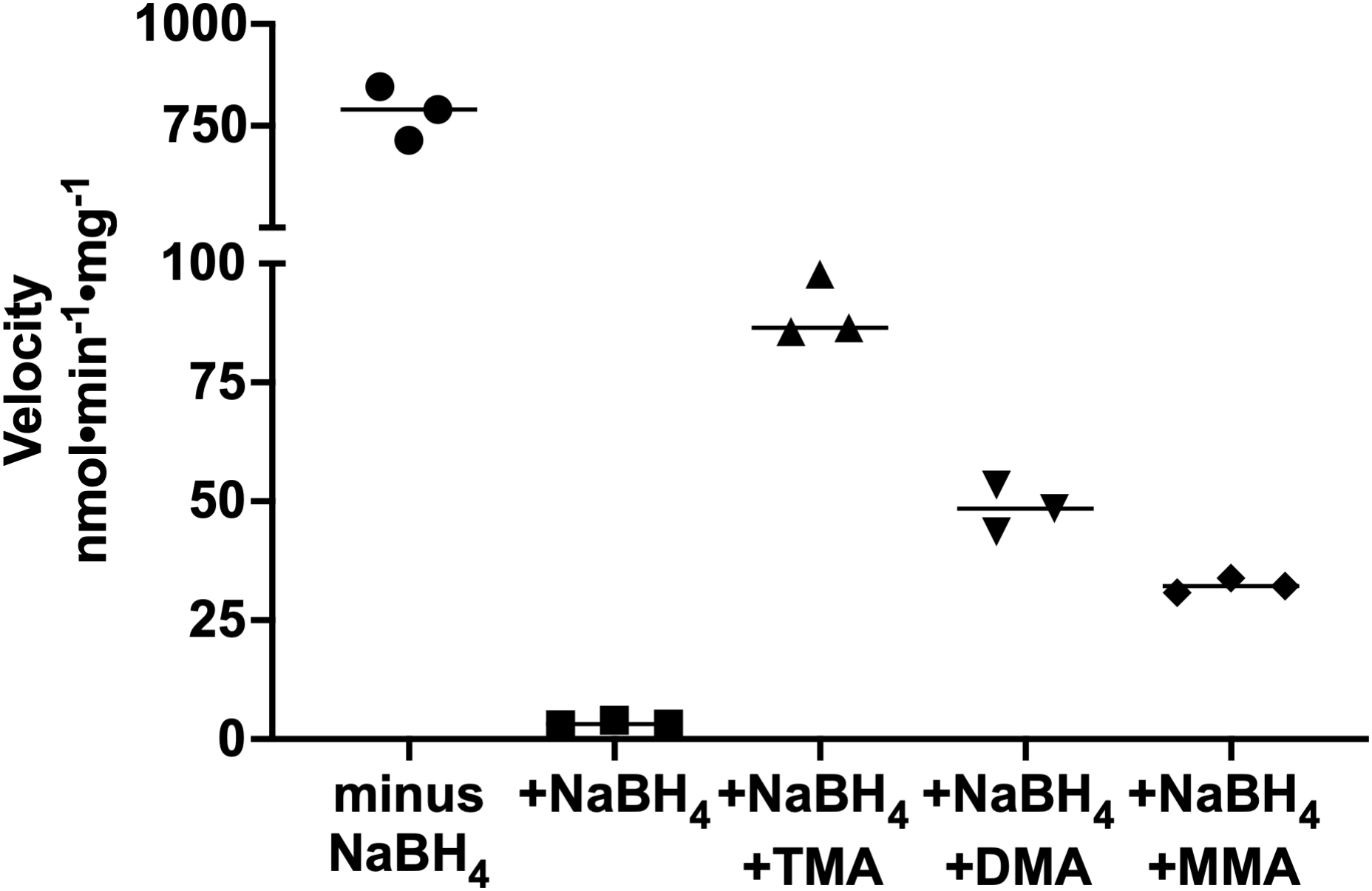
Substrates of MttB protect the enzyme against borohydride reduction. The effect of treating MttB with 5 mM borohydride was tested while the enzyme was simultaneously in the presence of 100 mM TMA, DMA, or MMA. Each of the data points are plotted from three technical replicates.

### The activity found in Pyl substituted enzyme preparations is sensitive to borohydride reduction

If the low activity found in the Pyl substitution variants of *M. barkeri* MttB is due to contamination with host *M. acetivorans* wild-type MttB1 or MttB2, this activity should still be sensitive to borohydride reduction. Therefore, we tested the activity remaining in preparations of the O:H and O:W MttB variants before and after a 10 minute exposure to 20 mM borohydride. The O:H variant initially possessed 0.8% of wild type activity, but no activity was detectable after exposure to borohydride for 5 minutes. Similarly, the O:W variant initially possessed 0.1% of wild type activity which not detectable after treatment with borohydride. These results are consistent with the remaining activity in the recombinant *M. barkeri* MttB Pyl substitution variants being due to the presence of intact Pyl in contaminating MttB1 and MttB2 from the host *M. acetivorans*.

### MtgB and MttB bring their substrates into similar space within their active sites

MttB was the first member of the TMA methyltransferase superfamily to be functionally identified (14, 41). The crystal structure of another superfamily member, MtgB or the glycine betaine methyltransferase, was recently solved in complex with glycine betaine (42). We aligned this structure with that recently obtained for MttB (20) and found that the two overlapped with an RMSD of 1.6 Å over 93% of the α-carbons. The nitrogen of the bound glycine betaine is 3.1 Å from the nitrogen of the TMA bound to pyrrolysine. When we modeled TMA joined to the imine carbon of pyrrolysine, the methyl groups of the TMA-Pyl adduct are now within 1.5 Å of the methyl groups of glycine betaine bound to MtgB (Fig. S2). That is, the methyl groups of the modeled TMA and that of the bound glycine betaine overlap within the RMSD of the entire alignment. This suggests that the TMA and the glycine betaine methyltransferases bring their substrate methyl groups into highly similar space within their respective TIM barrels.

## Discussion

It has long been posited that the Pyl residue is essential for the methylation of Co(I)-MttC with TMA as catalyzed by MttB (18, 19, 23). Here we employed two complementary techniques to test this idea directly using purified recombinant *M. barkeri* MttB made in *M. acetivorans*.

We first examined the necessity of Pyl for MttB activity using site directed mutagenesis. These experiments showed a great dependence of activity on Pyl. Substitution of Pyl with any of the tested residues resulted in the *M. barkeri* MttB variant having 100-fold less of the activity of the wild-type control. While this result could indicate that a Pyl-independent pathway to methyl transfer exists in the MttB active site, at least some, and perhaps all, of this remaining activity appears to be due to contamination with host wild-type MttB. Tandem MS analysis of tryptic digests from a O:H MttB preparation revealed an abundance of peptides unique to *M. barkeri* MttB but also traces of peptides unique to the MttB1 and MttB2 natively found in *M. acetivorans*. As *M. barkeri* MttB is a holohexamer (20), cross-species contamination of the purified recombinant *M. barkeri* MttB preparation appears to have occurred as the affinity-tagged *M. barkeri* MttB binds untagged native *M. acetivorans* MttB. The high level of average identity among the 3 types of MttB lends support to the idea that MttB from the two species bind to each other. The kinetic analysis we performed on two of the Pyl substitution variants is also consistent with activity arising from cross-species MttB contamination. For both enzymes, the Km for TMA was like that of wild-type MttB, but the maximum velocity was greatly decreased. Such a result would be expected if the two species’ MttB proteins had similar kinetics parameters and trace amount of *M. acetivorans* wild type enzyme were found in the recombinant MttB preparation. In any case, based on this experiment alone we can only conclude that loss of pyrrolysine drastically reduces activity. Future experiments employing a *M*. acetivorans strain lacking both native copies of *mttB* (currently unavailable) may produce a more definitive result.

In the proteomic analysis, some MttB peptides were identified as unique to *M. barkeri* Fusaro as well as *Methanosarcina thermophila* (Table S2, Table S3). Given that the latter species grows at temperatures 30°C higher than *M. barkeri*, and that we have never cultivated the Fusaro strain in the laboratory, these ‘unique’ peptides were individually examined to see if they might have derived from the *M. barkeri* MS enzyme. These were found to also be represented in *M. barkeri* MS MttB, or attributable to noisy spectra.

Further support for the importance of pyrrolysine in the MttB reaction also comes from its sensitivity to reduction by ese. The specificity of NaBH_4_ towards its targets has been illustrated by its use in different enzyme systems. Especially relevant is the reduction of imine bonds. For example, borohydride reduction of the imine bond formed between aspartate and pyridoxal phosphate stabilized this key intermediate in the active site of aspartate aminotransferase (37). Similarly, transaldolase B forms a imine bond between the substrate dihydroyxacetone and an active site lysine which is trapped by borohydride (36). Significantly, borohydride inhibits transaldolase B only in the presence of dihydroxyacetone, illustrating the specificity of the reduction for the imine bond formed between the substrate and the active site residue (43). Aside from imine bonds, borohydride is noted to reduce few other moieties in proteins. These include carbonyl groups in oxidatively damaged proteins (44), disulfide bonds (45), and acylphosphate linkages (46). None of these moieties are expected to be observed in MttB, and indeed the crystal structure of the protein revealed only the imine bond of Pyl as a susceptible borohydride target (20). Previous work in our lab with MtbB and MtmB, the methyltransferases specific for DMA and MMA, demonstrated that borohydride inhibited the activity of these enzymes in a CoM methylation assay. Mass spectrometry showed that reduction of the imine bond of pyrrolysine was the only detectable change in these proteins upon borohydride reduction (39). These considerations highlight the likelihood that the borohydride inhibition of MttB arises from the loss of the imine bond of pyrrolysine.

Perhaps the strongest argument that borohydride inhibits MttB by reduction of pyrrolysine is the protection afforded the enzyme by the presence of its substrates. As we show here, while the enzyme is highly active for TMA, it has low levels of activity of with MMA or DMA. Thus, we would predict all three of these substrates would form a methylamine-Pyl adduct prior to methylation of the corrinoid protein. Once formed, these adducts should prevent reduction by borohydride. Thus, the presence of the enzyme’s substrates would protect against borohydride reduction due to competition for the electrophilic imine bond. One possible issue we took care to address with this experiment is the relative instability of borohydride at non-basic pH values (47). We employed pH 8.0 for these experiments to maximize stability of NaBH_4_ as well as the protein. The solution pH of all additions was maintained at this same pH, and the reaction pH was tested before and after the reaction to ensure it was not changed by any components. These precautions should minimize pH as a variable in the experiment.

The robust activity of MttB with TMA relative to the other methylamines highlights the intrinsic specificity of the TMA methyltransferase for its preferred substrate. While the structure of the active site has revealed a mechanism by which protonation of the imine bond is facilitated coincident with TMA adduct formation (20)(Fig S1), how the low Km of MttB for TMA is achieved is unknown. Presumably a binding site specific for TMA exists within the active site which can increase the local TMA concentration near Pyl. Further work on this area is strongly warranted to further understanding of this aspect of how the 22^nd^ amino acid functions in the few pyrrolysyl-proteins known.

The TMA methyltransferase was the first characterized member of the MttB superfamily, a very large family of proteins with thousands of members. Only a small subsection of the family possesses Pyl. Over the past few years several of these non-Pyl proteins have been found to be methyltransferases whose substrates are quaternary amines with acidic functional groups such as carnitine, choline, γ-butyrobetaine, phophocholine, and glycine betaine (20, 31, 34, 48-50). Previously, we used Alphafold models (51) coupled with Autodock Vina (52) to predict binding sites for each of these substrates on their respective enzymes. We then compared these models to the known structure of MtgB, the glycine betaine methyltransferase, bound to its substrate. This analysis showed that each of these proteins position their substrates in nearly the same geometric space with respect to the rest of the proteins’ TIM barrels (42). When compared to MtgB, each superfamily member positioned its’ quaternary amine nitrogen within 2 Å of the glycine betaine nitrogen. This suggests these members of the superfamily bring their methyl groups into nearly the same position prior to methyl group transfer to the corrinoid protein. Here, we modelled the TMA-Pyl adduct (Fig. S1, Fig. S2) into the MttB crystal structure and aligned it with the crystal structure of MtgB bound to glycine betaine. This revealed a close alignment of the two proteins as well as their bound substrates. MttB appears to follow the rest of the investigated members of the superfamily in conserving the relative geometry of methylamine binding and how it is presented to the Co(I) of the bound cognate corrinoid protein.

Comparison of MttB superfamily members having quaternary amine substrates highlights the role that pyrrolysine has come to play in the MttB superfamily. The other members of the MttB superfamily bind quaternary amines having acidic functional groups. The acids appear to anchor the substrate in the bottom of the active site cavity thereby holding the quaternary amine nitrogen with its methyl groups in position for methyl group transfer to the incoming corrinoid protein. In MttB, the first identified member of the superfamily (42), Pyl appears to act as an adapter molecule which anchors TMA and orients the resultant quaternary amine out from the active site towards the incoming corrinoid protein. It is striking how well pyrrolysine fits into this role of “handle” for TMA, thereby allowing the namesake of the MttB superfamily to be only member known to utilize a tertiary amine as a substrate.

### Experimental Procedures

#### Construction of expression plasmids

The primers used are listed in Table S4. The *mttB* gene was PCR amplified from *Methanosarcina barkeri* DSM 800 genomic DNA and inserted into pGEM-T vector bearing the *Methanosarcina barkeri* Fusaro methyl-CoM promoter (PMCR). A C-terminal hexahistidine tag was added to *mttB* gene during amplification. The plasmid sequence containing *mttB* and PMCR was removed from PGEM-T and inserted into the *Methanosarcina acetivorans* C2A shuttle vector pWM311 using the SphI sites upstream of the PMCR region and downstream of the *mtmB1* gene in the pGEM-T region, resulting in plasmid pTB311. To replace pyrrolysine with different amino acids in the His-tagged MttB, site-directed mutagenesis of *mttB* in pTB311 was performed changing the TAG codon to alternative codons. The *mttC* gene from *M. barkeri* MS was amplified and inserted into pTB311 to generate plasmid pTC311 to produce C-terminally His-tagged MttC. The desired plasmids were confirmed in all cases by sequencing of the insert.

#### Polyethylene glycol 4000 mediated transformation into *Methanosarcina acetivorans* C2A

Plasmids were transformed into *M. acetivorans* using anaerobic polyethylene glycol 4000-mediated transformation (53) which was then plated onto agar high-salt medium (54) supplemented with 125 mM methanol, 40 mM acetate (HSMA medium) and 2 µg/ml puromycin. Plates were incubated in a 37°C anoxic chamber with a gas phase of 0.01% H_2_S, 20% CO_2_ in N_2_ for 2 weeks, resulting in *Methanosarcina acetivorans* colonies transformed with plasmids of interest. Plasmid DNA from puromycin-resistant colonies was isolated and transformed into *E. coli*. Isolated plasmid DNA from *E. coli* was then sequenced to verify the presence of the correct gene with any of the desired mutations.

#### Isolation of *M. barkeri* MS hexahistidine-tagged MttB and MttC

*Methanosarcina acetivorans* C2A cells containing the designed plasmids were grown at 37°C in HSMA medium supplemented with 2 µg/ml puromycin in 15-liter glass carboys with an 80% nitrogen, 20% CO2 gas phase. Carboys were harvested anaerobically at late logarithmic phase four days after inoculation. Cell pellets were immediately frozen in liquid nitrogen and stored at –80°C prior to use.

Cells were lysed using a French pressure cell in 500 mM NaCl and 10 mM imidazole in 20 mM sodium phosphate buffer, pH 7.4, centrifuged, and the supernatant loaded onto a 1 ml HiTrap HP column (GE Healthcare Bio-Sciences, Piscataway, NJ). Bound protein was then eluted with a gradient of 10–500 mM imidazole in 500 mM NaCl and 20 mM sodium phosphate, pH 7.4. Both MttB and MttC eluted at 200 - 250 mM imidazole during their individual purifications. MttB fractions were then pooled and used in the subsequent experiments.

MttC fractions were pooled and exchanged into 50 mM NaCl in 50 mM MOPS buffer, pH 7.0. MttC was then loaded onto a Mono-Q HR 10/10 column (Amersham Biosciences, Piscataway, N.J.). Bound protein was then eluted with a 240 ml gradient of 50– 500 mM NaCl in 50 mM MOPS buffer, pH 7.0. The percent corrinoid per nmol MttC was determined (55) and averaged 92%.

#### Spectrophotometric assay for MttB activity

Reactions were followed using a Hewitt Packard (Palo Alto, CA) 8453 photodiode array spectrophotometer. Unless indicated otherwise the 100 ul reaction mix contained 2 mM Ti(III)-citrate, 2.5 mM ATP, 2.5 mM MgCl_2_, 1-5 μM RamA, 30 μM MttC. 0.1 to 1 μM MttB. and 1 mM TMA in 22 mM PO4 buffer, pH 7.2 in an anaerobic cuvette with a nitrogen gas phase. Prior to assay, MttC was reduced to Co(I)-MttC using RamA and ATP (56). Reduction of MttC was followed by a decrease in absorbance at 386 nm over time. The methylation of MttC by MttB upon TMA addition was followed by an increase in absorbance at 534 nm. The specific activities were determined based on the Δε which were calculated empirically (Table S1).

#### Mass spectral analysis of *M. barkeri* MttB variants recombinantly produced in *Methanosarcina acetivorans*

Protein samples were reduced, alkylated, and digested with trypsin overnight at 37°C using the S-Trap (ProtiFi, Fairport, NY, USA) workflow. Prior to MS/MS analysis, the resulting peptide samples were separated by nano-liquid chromatography (nano-LC). Tandem mass spectrometry data were acquired using an Orbitrap Fusion Eclipse mass spectrometer (Thermo Fisher Scientific, Waltham, MA, USA) with a 1-hour LC gradient. Raw mass spectrometry data were analyzed using Proteome Discoverer (Thermo Fisher Scientific) with the Sequest search engine against a combined database containing Common_Contamination_Proteins-cRAP_LZ.fasta and Uniprot_Archaea_Reviewed_20261029.fasta (20,887 entries). The Sequest search parameters included a fragment ion mass tolerance of 0.50 Da and a precursor ion mass tolerance of 10 ppm. Carbamidomethylation of cysteine was specified as a fixed modification, while deamidation of asparagine and glutamine and oxidation of methionine were specified as variable modifications. Scaffold (Proteome Software, Inc., Portland, OR, USA) was used to assemble and analyze the search results.

The relative abundance of individual MttB proteins was estimated based on the summed peak areas of their unique peptides detected by ion current. The percentage (%) of each identified MttB protein was calculated relative to the total peak area of unique peptides from all identified MttB proteins.

#### NaBH_4_ treatment of MttB

MttB was treated with the indicated concentrations of NaBH_4_ (Sigma-Aldrich, St. Louis, MO) in 100 mM HEPES and 20 mM NaHCO_3_, pH 8.0 and incubated at 37°C for 5 minutes. The remaining NaBH_4_ was then removed by passing the treated protein samples through 1 ml Sephadex G-25 (Sigma-Aldrich, St. Louis, MO) spin columns (40) pre-equilibrated with 100 mM HEPES, pH 8.0. The protein concentrations were quantitated using the BCA protein assay (57). For the substrate protection studies, the MttB was initially pre-incubated for 30 minutes at 37°C in the presence of 100 mM TMA, 100 mM DMA, or 100 mM MMA followed by treatment with 5 mM NaBH4 for 5 minutes prior to rapid buffer exchange by spin column. The treated proteins were then assayed as described above.

## Data Availability

The mass spectrometry proteomics data have been deposited to the ProteomeXchange Consortium via the PRIDE partner repository (58) with the project accession number PXD087758. and project DOI 10.6019/PXD087758. All other discussed data can be found in the manuscript, supporting files, and cited references.

## NOTE FOR REVIEWERS

The proteomic dataset of the isolated MttB enzyme variants is available at the PRIDE repository and will be made available to the public upon acceptance of this paper. During the review process, the dataset can be accessed at the repository before public release using the accession number and token below:

Accession Number: PXD087758

Token: 4K2KLZZ9fShH

