## Supplemental Methods Figs. Table. for "Pyrrolysine is a critical residue in MttB, the trimethylamine methyltransferase"

### The role of pyrrolysine in catalysis by the TMA methyltransferase MttB

By

*To whom correspondence should be addressed: Joseph A. Krzycki: Department of Microbiology, The Ohio State University, Columbus OH 43210; Krzycki.1@osu.edu; (614) 292-1578; Fax. (614) 292-8120.


This document contains Figures S1 and S2 and Tables S1 and S4. Tables S2 and S3 are separate Excel files.

Supplemental Methods.

### Protein Digestion via STrap

20uL of the eluents were taken for trypsin digestion. First, 20uL of 10% SDS in 50mM TEAB (Triethylamonium bicarbonate) was added to the samples to make the final concentration of SDS at 5%. 5 µL of 50 mM ABC containing 5 µg/µL DTT was added and the sample was incubated at 65 °C for 15 min followed by addition of 5 µL of 50 mM ABC containing 15 µg/µL iodoacetamide (incubated at RT for 15 min in the dark). Samples were then acidified by adding 12% phosphoric acid (1:10 v/v acid to sample). 265uL of TEAB (Triethylammonium bicarbonate, 1M)/MeOH (10:90 v/v) was added and then loaded to S-trap for further washes. Samples was centrifuged at 4000g for 3 min (4C) to remove supernatant. 150uL of TEAB (Triethylamonium bicarbonate, 1M)/MeOH (10:90 v/v) was added to the trap as wash solution and the trap was washed 3 times. After the final wash, sequencing grade trypsin dissolved in 50mM TEAB was added and digested O/N at 37 °C. The following day, peptides were eluted from the trap by adding 40uL of 50mM TEAB, 0.1% FA and 0.1% FA in Acetonitrile (50:50), sequentially. The sample was pooled together and dried in a vacufuge and resuspended in 20 µL of 50 mM acetic acid. Peptide concentration was determined by nanodrop (A280nm).

### Orbitrap Fusion

Nano-liquid chromatography-nanospray tandem mass spectrometry (Nano-LC/MS/MS) of protein identification was performed on a Thermo Scientific orbitrap Fusion mass spectrometer equipped with an nanospray FAIMS Pro™ Sources operated in positive ion mode. Samples (1ug) were separated on an easy spray nano column (Pepmap™ RSLC, C18 3µ 100A, 75µm X250mm Thermo Scientific) using a 2D RSLC HPLC system from Thermo Scientific. Each sample was injected into the µ-Precolumn Cartridge (Thermo Scientific) and desalted with 0.1% Formic Acid in water for 5 minutes. The injector port was then switched to inject mode, and the peptides were eluted off of the trap onto the column. Mobile phase A was 0.1% Formic Acid in water and acetonitrile (with 0.1% formic acid) was used as mobile phase B. Flow rate was set at 300nL/min. Mobile phase B was increased from 2% to 5% in 5 min and then increased from 5-16% in 40min and again from 16%-25% in 10 min and then from 25-32% in another 10min. Mobile phase B was increased again to 90% in 1 min and then kept at 90% for another 2 min before being brought back quickly to 2% in 1 min. The column was equilibrated at 2% of mobile phase B (or 98% A) for 12 min before the next sample injection

MS/MS data was acquired with a spray voltage of 1.95 KV and a capillary temperature of 305 °C is used. The scan sequence of the mass spectrometer was based on the preview mode data dependent TopSpeed™ method: the analysis was programmed for a full scan recorded between *m/z* 375-1500 and a MS/MS scan to generate product ion spectra to determine amino acid sequence in consecutive scans starting from the most abundant peaks in the spectrum in the next 3 seconds. To achieve high mass accuracy MS determination, the full scan was performed at FT mode and the resolution was set at 120,000 with internal mass calibration. Three compensation voltage (cv=-50, -65, -80v) were used for samples acquisition. The AGC Target ion number for FT full scan was set at $4 \times 10^5$ ions, maximum ion injection time was set at 50 ms and micro scan number was set at 1. MSn was performed using HCD in ion trap mode to ensure the highest signal intensity of MSn spectra. The HCD collision energy was set at 32%. The AGC Target ion number for ion trap MSn scan was set at 3.0E4 ions, maximum ion injection time was set at 35 ms and micro scan number was set at 1. Dynamic exclusion is enabled with a repeat count of 1 within 60s and a low mass width and high mass width of 10ppm.

Data were searched using Sequest via ProteomeDiscoverer (version 2.4 Thermo Scientific,) and the database searched against the most recent Uniprot databases. The mass accuracy of the precursor ions was set to 10ppm, accidental pick of 1 $^{13}C$ peaks was also included in the search. The fragment mass tolerance was set to 0.5 Da. Carbamidomethylation (Cys) is used as a fixed modification and considered variable modifications were oxidation (Met) and deamidation (N and Q). Four missed cleavages for the enzyme were permitted. A decoy database was also searched to determine the false discovery rate (FDR) and peptides were filtered according at 1% FDR. Proteins identified with at least two unique peptides were considered as reliable identification. Any modified peptides are manually checked for validation.

### Quantitation

Relative quantitation can also be done using label free quantitation mass spectral peak intensity approach. Peptide precursor (MS1) intensities from the modified and unmodified peptides were generated from ProteomeDiscoverer Srquest search and summed up for quantitation comparison. Intensities of the proteins were normalized using total protein intensity and “low abundance resampling” was used as Imputation Mode. Student T test was used to evaluate the significance of expression level in between the two groups. Proteins with a p value less than 0.05, with fold change >=2 are considered as up-regulation while fold change <=0.5 are considered as down-regulation.

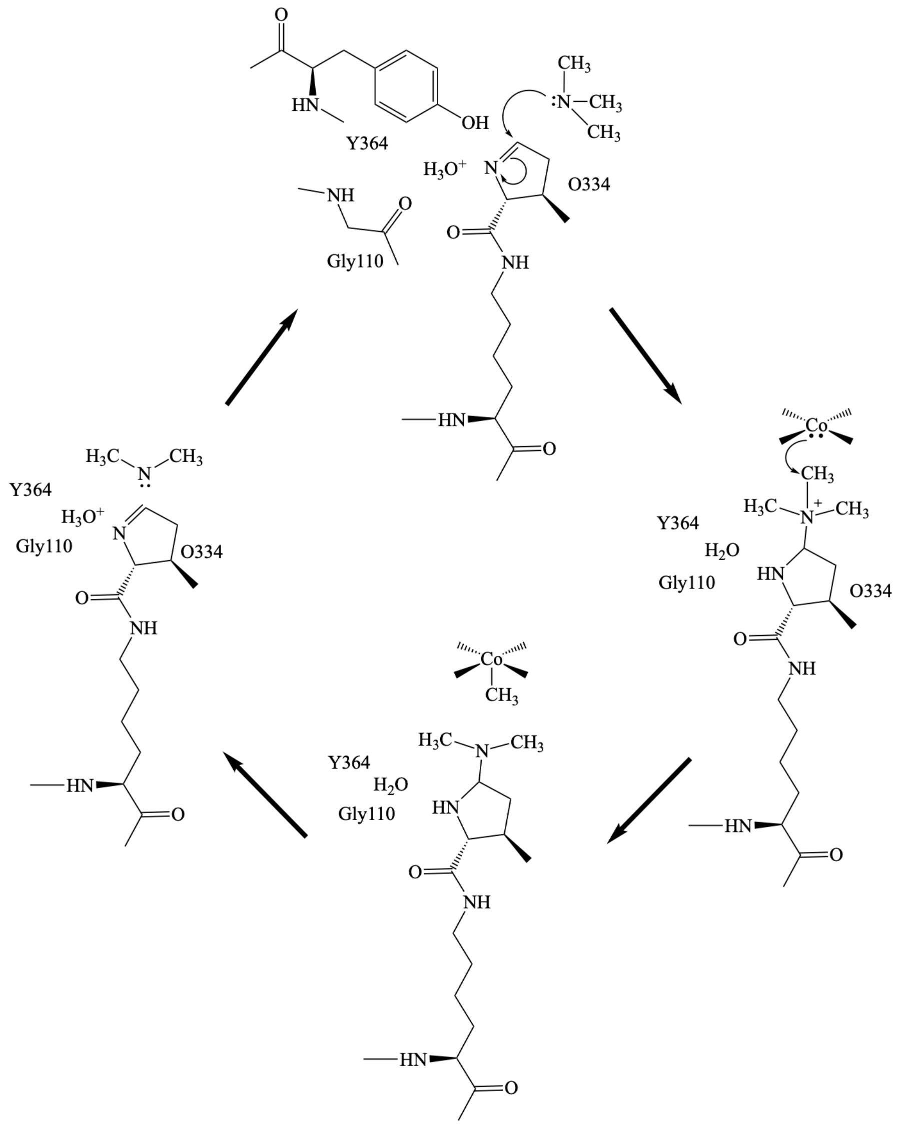


Fig. S1. Pyrrolysine function during MttB methylation of Co(I)-MttC. Trimethylamine is proposed to first form an adduct with pyrrolysine. Formation of the adduct is facilitated by the nearby presence in the active site of Y364 and Gly 110 which H-bond to a hydronium ion which can donate a proton to the imine nitrogen. The pyrrolysine positions MttB within a short distance of the cognate corrinoid protein’s highly reduced cobalt ion for subsequent methyl group transfer. Dissociation of the product dimethylamine can lead to re-protonation of the catalytic water setting up formation of the next cycle of catalysis.

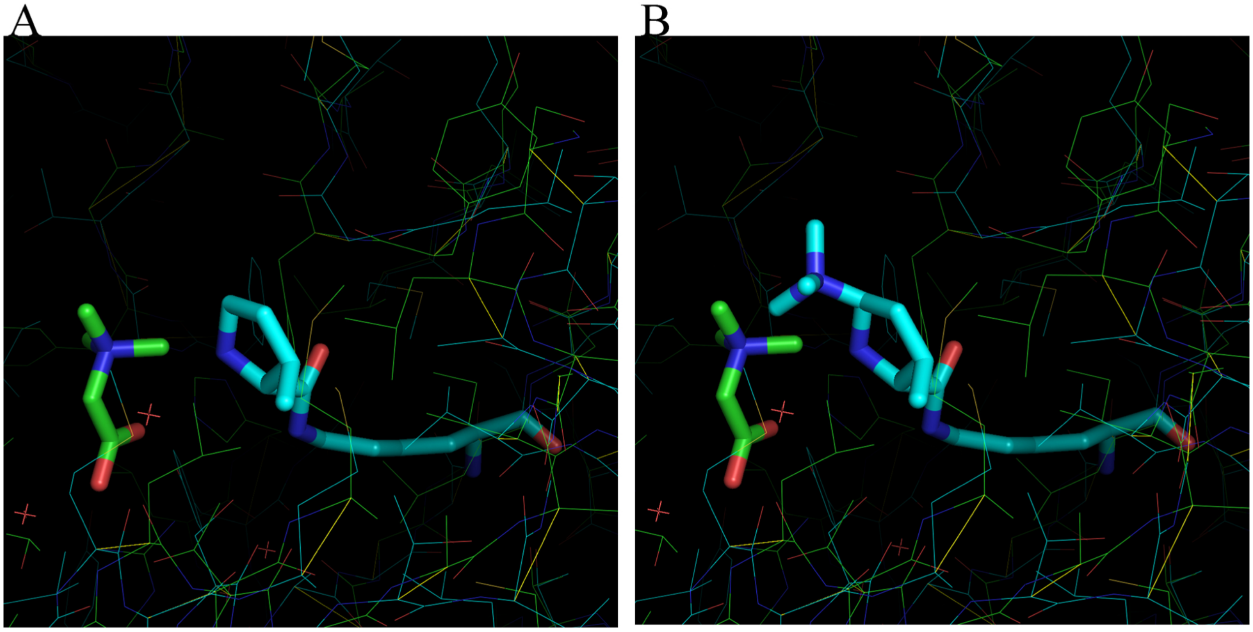



Fig. S2. An overlay of MtgB, the glycine betaine methyltransferase, and MttB reveals the two MttB superfamily members closely align their substrates. (A) Closeup of the aligned active sites shows the glycine betaine bound to MtgB in the solved structure while the MttB was solved in the absence of substrate. (B) The same portion of the aligned active sites, but the TMA-pyrrolysine adduct was modelled into the MttB active site.

| Wavelength (nm) | ε [Co(I)]<br>($mM^{-1}$ $cm^{-1}$) | ε [Co(II)]<br>($mM^{-1}$ $cm^{-1}$) | ε [MeCo(III)]<br>($mM^{-1}$ $cm^{-1}$) | Δε<br>Co(II)→Co(I)<br>($mM^{-1}$ $cm^{-1}$) | Δε<br>Co(I)→MeCo(III)<br>($mM^{-1}$ $cm^{-1}$) |
| --- | --- | --- | --- | --- | --- |
| **386** | 30.3 | 10.5 | 10.2 | 19.9 | -20.10 |
| **475** | 2.12 | 11.8 | 7.23 | -9.66 | 5.11 |
| **534** | 3.71 | 4.95 | 10.6 | -1.24 | 6.90 |

**Table S1.**Extinction coefficients for redox states of MttC. Each redox state of MttC displays distinct UV/vis spectra. Extinction coefficients for each state were experimentally determined using RamA to catalyze reduction of Co(II)-MttC to Co(I)-MttC and MttB to catalyze methyl group transfer from TMA to MttC, forming methyl-Co(III)-MttC (MeCo(III)). Each value is the mean of triplicate assays.

| MUTATION | FORWARD PRIMER | REVERSE PRIMER |
| --- | --- | --- |
| **Y364F** | GCCGGTGCCAACACCATCTTCGGAGCTGGAATGCTTGAGC | GCTCAAGCATTCCAGCTCCGAAGATGGTGTTGGCACCGGC |
| **O334E** | CCCTCCTATGTGGCAGGTTCCGAGTCTGATGCCAAGGTTCCGGACGAC | GTCGTCCGGAACCTTGGCATCAGACTCGGAACCTGCCACATAGGAGGG |
| **O334H** | CCCTCCTATGTGGCAGGTTCCCACTCTGATGCCAAGGTTCCGGACGAC | GTCGTCCGGAACCTTGGCATCAGAGTGGGAACCTGCCACATAGGAGGG |
| **O334K** | CCCTCCTATGTGGCAGGTTCCAAGTCTGATGCCAAGGTTCCGGACGAC | GTCGTCCGGAACCTTGGCATCAGACTTGGAACCTGCCACATAGGAGGG |
| **O334R** | CCCTCCTATGTGGCAGGTTCCAGATCTGATGCCAAGGTTCCGGACGAC | GTCGTCCGGAACCTTGGCATCAGATCTGGAACCTGCCACATAGGAGGG |
| **O334W** | CCCTCCTATGTGGCAGGTTCCTGGTCTGATGCCAAGGTTCCGGACGAC | CCCTCCTATGTGGCAGGTTCCCCATCTGATGCCAAGGTTCCGGACGAC |

**Table S4.** Primers used in this study to generate pyrrolysine substitution mutants.
